# Interpretable multiway modelling of flux samples of genome-scale metabolic models reveals metabolic responses and interaction-associated variation in monocultures and a synthetic microbial community

**DOI:** 10.64898/2026.12.01.769435

**Authors:** Zhongyuan Lu, Maria Suarez-Diez, Pieter Candry, Edoardo Saccenti

## Abstract

Flux sampling of genome-scale metabolic models across different conditions introduce inherently multidimensional datasets, yet they are often analyzed based on comparing fluxes through individual reactions or simplified into principal components, thereby obscuring coordinated biological responses across multiple dimensions. Here, we implemented parallel factor analysis (PARAFAC) and Coupled PARAFAC, as an interpretable framework for analysing multiway flux sampling data while preserving their original data structure. Using simulated metabolic flux datasets from genome-scale metabolic models of *Escherichia coli* and a synthetic community of *Lactobacillus plantarum* and *Saccharomyces cerevisiae*, we characterized coordinated metabolic response patterns, distinguished common metabolic responses from organism-specific adaptations, and linked latent components to biological processes and experimental conditions in the monoculture and co-culture systems. We suggested that organisms in cross-feeding communities may experience common ecological transitions while responding through distinct metabolic strategies. We illustrated how tensor-based multiway modelling framework can retain multidimensional structure of flux sampling data, reveal interpretable microbial metabolic responses, and generate biologically testable hypotheses from complex microbial datasets.

**Graphical abstract:** 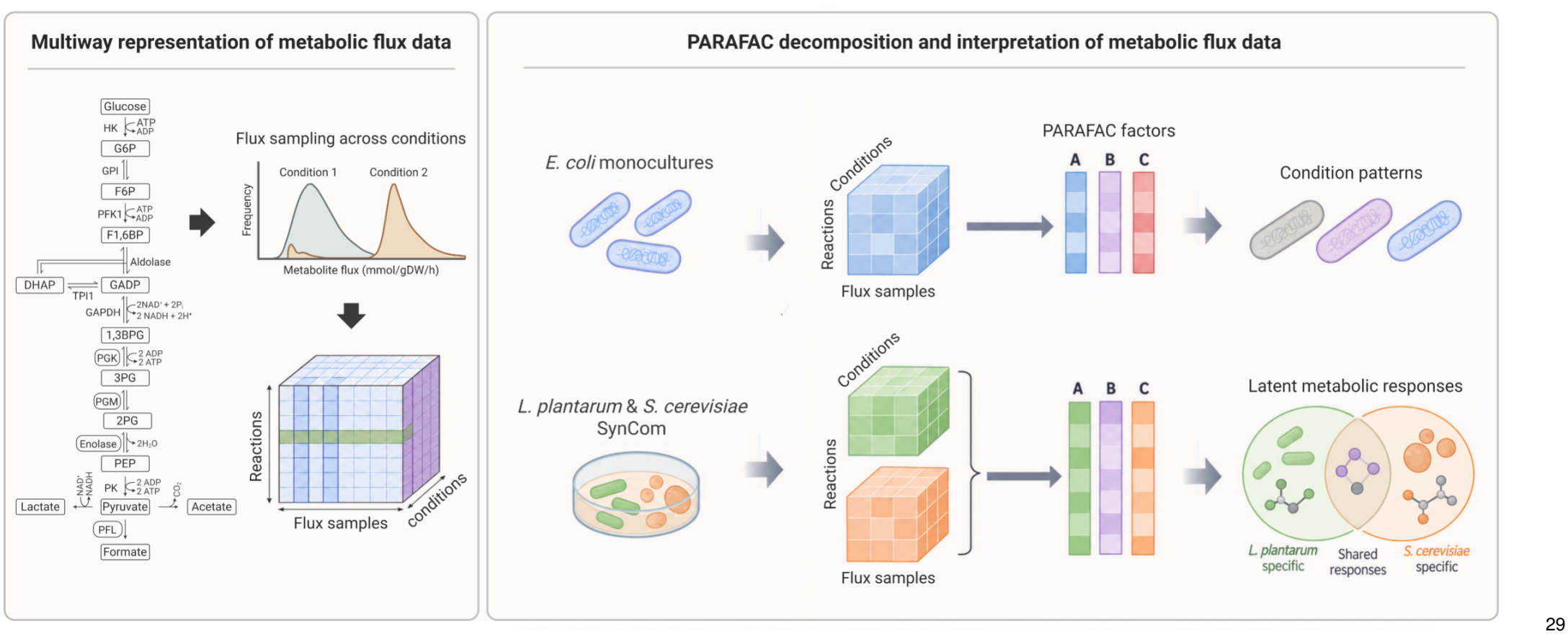

## INTRODUCTION

Microbial systems are inherently dynamic and context-dependent: metabolic behaviour and growth are shaped by nutrient availability, environmental conditions, physiological state, and interactions with other organisms^1^. Genome-scale metabolic models (GEMs) provide a system-level framework for representing the metabolic capabilities of microbial systems and to predict their behaviour in defined environments^2^. Given a set of environmental constraints, GEMs can describe the metabolic space accessible to an organism under the steady state assumption, that is, reaction fluxes conform to the metabolic network, while ensuring no net accumulation of intracellular metabolites or depletion of the metabolite pool available. The accessible metabolic space can be explored through reaction flux sampling^3 4^ where each sample corresponds to a vector of reaction fluxes compatible with the constraints imposed on the metabolic model. The flux sampling solution is inherently multivariate, with usually thousands of sampled fluxes (observations) for hundreds or thousands of reactions (variables) which can be conveniently arranged in matrix **X**, i.e. a two-way array of dimensions *fluxes × reactions*. When flux solutions are obtained under different conditions or sets of conditions, the flux sampling solution is a multiway array. For instance if *I* fluxes are obtained for *J* reactions under *K* experimental conditions, the flux values can be organized in a *I × J × K* dimensional array **<u>X</u>**, as shown in Figure 1. Exploring such complex flux structures while preserving the relationships among the dimensions of the multiway data is both critical and challenging.

**Figure 1:**
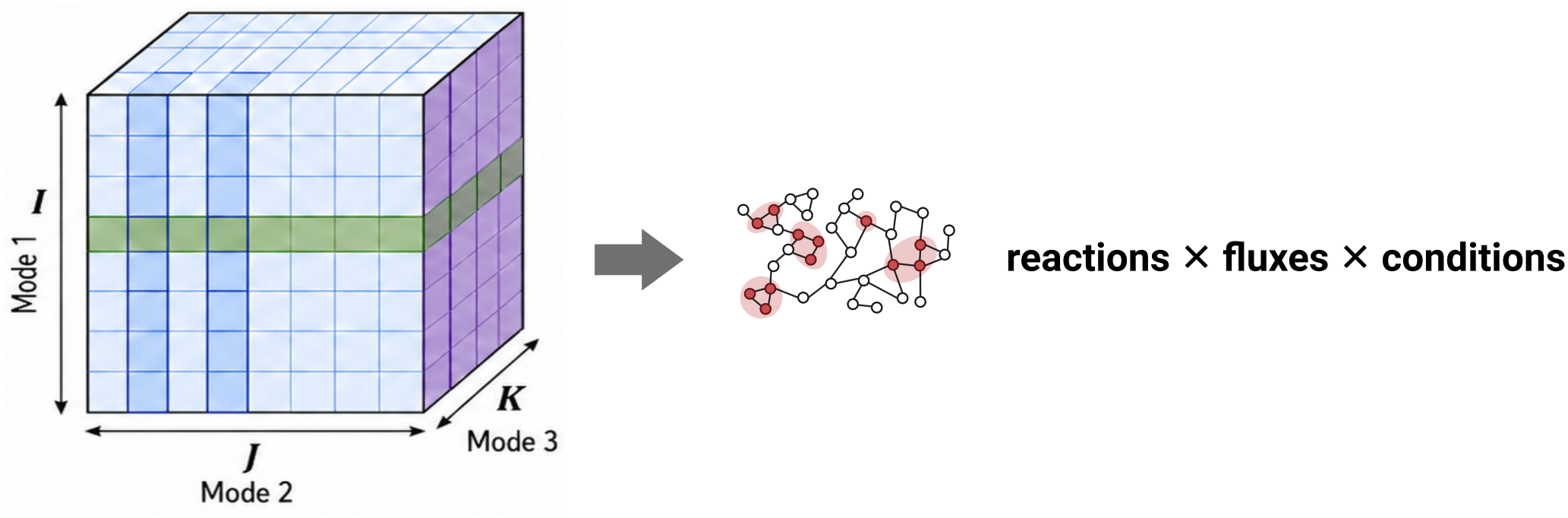
PARAFAC representation of genome-scale metabolic flux data. Flux sampling data are arranged as a three-way tensor with modes (i.e., tensor dimensions) *I*, *J*, and *K* corresponding to reactions, flux samples, and conditions. The green slab illustrates the flux profile of one reaction across samples and conditions, while the network schematic represents the underlying GEM from which the reaction fluxes are derived. PARAFAC decomposes this tensor into components that capture coordinated variation across the three modes.

Parallel factor analysis (PARAFAC)^5^, also known as canonical polyadic decomposition (CANDECOMP)^6^, is a tensor-decomposition method for analysing multiway datasets, in which measurements are organized along more than two data dimensions^7^ (Figure 1). Tensors are generalizations of matrices to three or more dimensions, which offer opportunities to evaluate relationships while retaining the original data structure^8^. As an extension of PCA, PARAFAC decomposes a multi-way dataset (also called a *tensor*) into a limited number of latent components, with each component represented by one loading profile for each data dimension. Rather than summarizing variations only along a single axis, each component of a PARAFAC model links information across all dimensions of the dataset. The unique loading profiles associated with each data dimension indicate which variables contribute the most strongly to a component and how the underlying pattern is expressed across the different dimensions of the data set. By analysing multiple dimensions simultaneously, PARAFAC can be used to identify latent patterns that connect different layers of microbial behaviours^9^.

PARAFAC is particularly attractive for metabolic networks at the genome scale because it reduces the dimensionality of flux sampling data while preserving their multiway structure, thereby producing interpretable components that link coordinated variation in reaction fluxes to specific conditions. Extensions of PARAFAC exist that allow the joint modelling of distinct multi-way arrays^10^ as those arising from flux sample analysis of multiple organisms simultaneously, as in the case of a microbial community formed by two bacteria as shown in Figure 4A. PARAFAC and its extensions could be effectively applied to investigate how and to what extent GEM-derived flux data capture structured metabolic variation associated with environmental or physiological changes, and whether such variation can be resolved into biologically meaningful reaction- and pathway-level response patterns using PARAFAC.

In this study, we applied PARAFAC to the GEM flux sampling data of a bacterial monoculture formed by *Escherichia coli* and to a synthetic community (SynCom) formed by *Lactobacillus plantarum* and *Saccharomyces cerevisiae*, both simulated, modelled and analysed under different conditions to evaluate whether PARAFAC can recover condition-dependent metabolic patterns and microbial interactions. We presented a systematic framework for interpreting flux sampling data from GEMs and illustrated the potential of the interpretable multiway modelling for a wider range of microbial data analysis and biological applications.

## RESULTS

In this work we combined two distintic modelling approaches: and to avoid ambiguity, we will use the term “metabolic models” when referring to GEM and to modelling of metabolisms (see Section “Genome scale metabolic modelling”) and the term “model” when referring to the PARAFAC mathematical decomposition of the multiway flux data (see Section “PARAFAC model”)

### PARAFAC captures interpretable metabolic adaptations to growth rate and oxygen availability in *E. coli*

To demonstrate whether PARAFAC can recover biologically meaningful structure from condition-dependent flux data of a GEM, we began with two models in *E. coli*, evaluating the impact of changes in (i) growth rate and (ii) oxygen availability on metabolic model fluxes. To do this, we fitted PARAFAC models to flux sampling data of the *E. coli* metabolic model under different conditions. The first set represented variations in the growth rate, whereas the second set represented aerobic and anaerobic growth conditions.

For the growth-rate dataset, increasing the number of PARAFAC model components resulted in marginal improvements of model fit (one-component, 91.81%; two-component, 92.87%; three-component, 93.4%), whereas CC (Core Consistency) (Eq. (5)) declined substantially (one- and two-components, 100; three-component, 50) (Figure 2B; Table S1). Therefore, a two-component model was selected to represent the growth-rate dataset for *E. coli*. The resulting condition loadings separated the low-growth condition from the intermediate- and high-growth states along component 1, while also distinguishing the highest growth rate along both component 1 and 2 (Figure 2C). Reaction loadings suggested distinct flux patterns captured by each component, where respiration and associated transport contributes strongly to component 1 and lactate and phenylacetaldehyde transport contribute strongly to component 2 (Figure 2D) (Lists of top 100 reactions of each component are available in Supplementary file 1).

**Figure 2:**
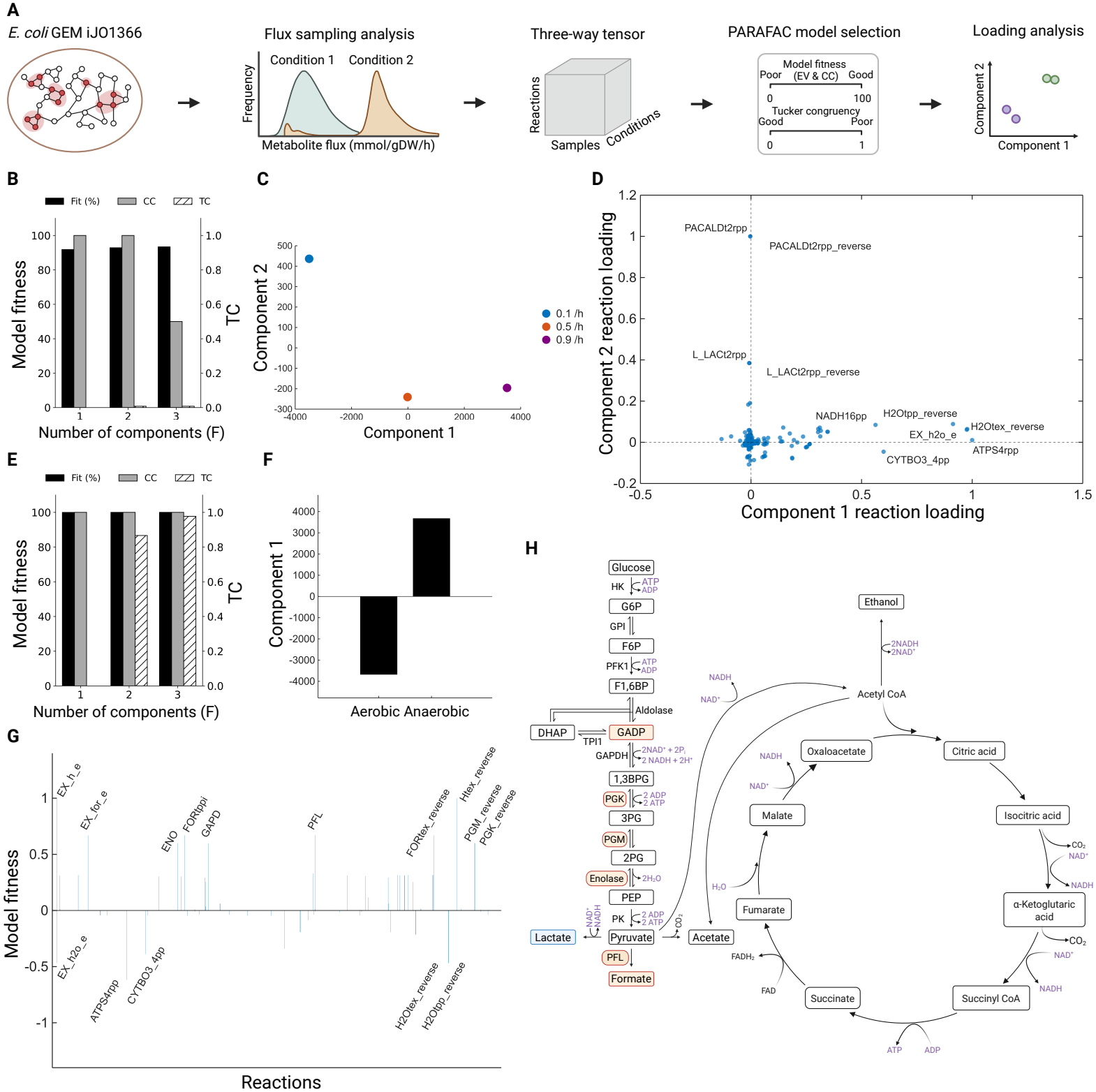
PARAFAC model selection and interpretation of flux-sampling data from the *Escherichia coli* genome-scale metabolic model. (A) Graphical overview of PARAFAC for *E. coli* iJO1366 genome-scale metabolic model (GEM) across experimental conditions. Flux distributions of the *E. coli* GEM are organized into a three-way tensor comprising reactions × samples × conditions. Candidate PARAFAC models are evaluated by model diagnostics, followed by loading analysis (B) Model-selection results for the *E. coli* growth-condition tensor constructed from flux-sampling outcomes at growth rates of 0.1, 0.5, and 0.9 *h^−^*^1^. Explained variation (EV) (4) and core consistency (CC) (5) are shown on the left axis, whereas the maximum absolute Tucker congruency (TC) (8) is shown on the right axis for candidate PARAFAC models with one to three components. (C) Condition-mode loadings of the selected two-component growth model. The three growth-rate conditions were labelled by different colors. (D) Model-selection results for the *E. coli* oxygen-availability tensor comparing aerobic and anaerobic conditions. Candidate models with one to three components were evaluated using EV (4), CC (5), and TC (8). (E) Condition-mode loading for the selected one-component oxygen-availability model. (F) Reaction-mode (2583 reactions after filtering zero-flux reactions) loadings for the selected two-component growth model. Each point represents a metabolic reaction, and reactions distant from the origin contribute most strongly to the component structure. (G) Reaction-mode (2518 reactions after filtering zero-flux reactions) loadings for the selected one-component oxygen-availability model. Each bar represents a metabolic reaction, and reactions distant from the origin contribute most strongly to the component structure. (H) Representation of central carbon metabolism of *E. coli*. Highly contributed reactions of the PARAFAC models of *E. coli* were highlighted. Blue for reactions from the growth-rate model; orange for reactions the oxygen-availability model; purple for reactions from both models.

Next, we evaluated the response of *E. coli* to oxygen availabilty in order to compare aerobic and anaerobic growth: A one-component PARAFAC model was sufficient to explain most of variation in the data (Figure 2E). Though the model fit and CC improved slightly at higher-rank models (one-component, 99.94%; two- and three-components; 100%), the considerable increase of Tucker congruency (Eq. (6)) indicated model degeneracy in 2- and 3-rank models (two-component, 0.8644; three-component, 0.977) (Figure 2F; Table S1). The aerobic and anaerobic growth conditions were separated along the only component (Figure 2G) (Lists of top 100 reactions of the component is available in Supplementary file 2) and separation was characterized by strong contributions of glycolysis/fermentation and energy-related reactions, including enolase (ENO), pyruvate formate lyase (PFL), and ATP synthase (ATPS4rpp), etc. (Figure 2F). Comparing the high-loading reactions of both models suggests that variations in growth rate or oxygen availability have a strong influence on the utilization patterns of pathways in central carbon metabolism and on the relative weight of pathways associated to respiration or fermentation in *E. coli* (Figure 2H).

### Pathway enrichment analysis of PARAFAC loadings demonstrated distinct drivers of growth- and oxygen-dependent metabolic variation in *E. coli*

Pathway-level enrichment of reaction loadings revealed distinct metabolic patterns captured by the two growth-associated PARAFAC components. Component 1 of the growth-rate model was characterized by enrichment of glycolysis/gluconeogenesis, the pentose phosphate pathway, the citrate cycle and oxidative phosphorylation, highlighting central carbon and energy metabolism (Figure 3A). Component 2 shared enrichment of central carbon pathways but also featured glyoxylate and dicarboxylate metabolism and fatty acid degradation, indicating a complementary pattern of carbon metabolism (Figure 3B).

**Figure 3:**
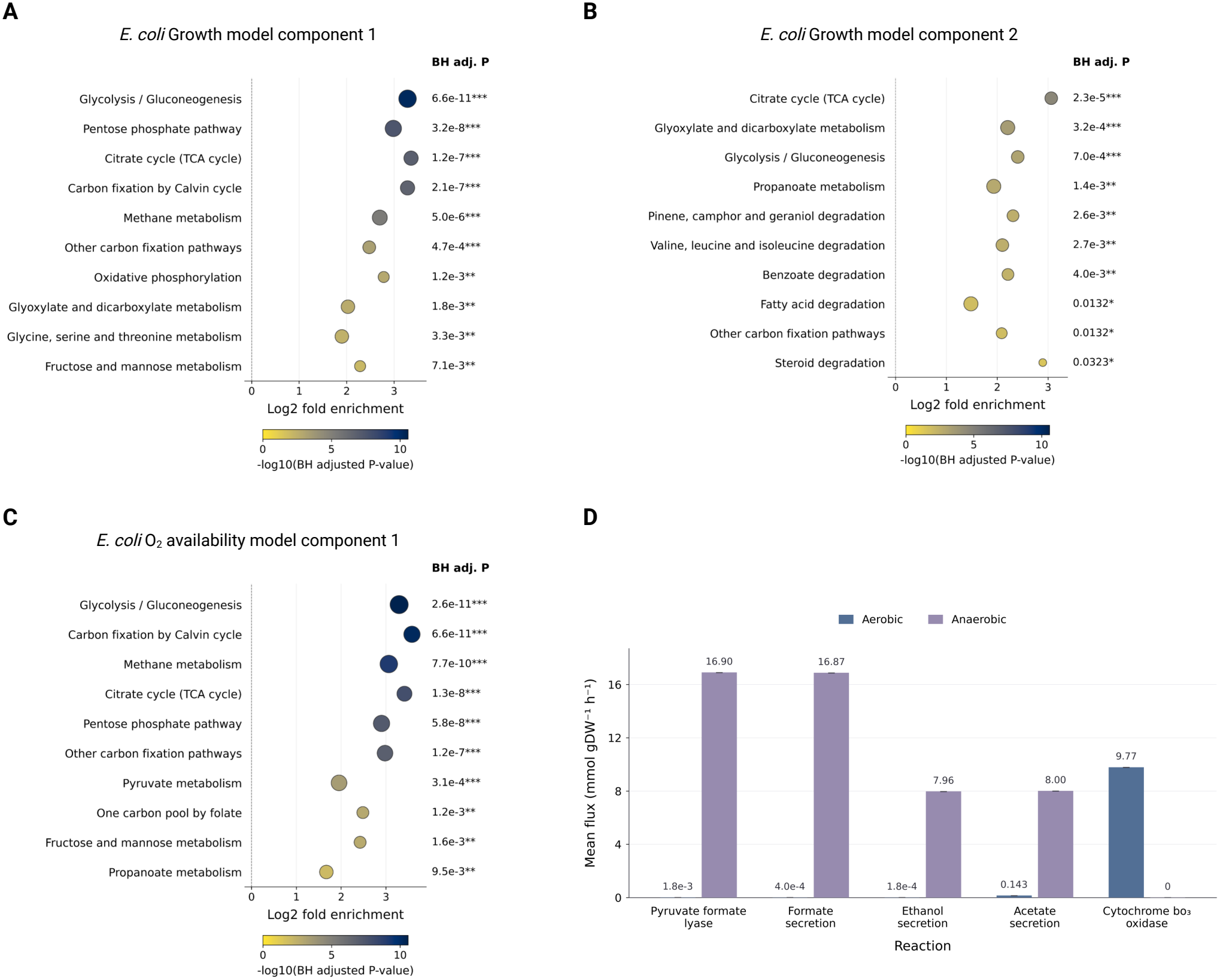
Metabolic pathway analysis for *E. coli* growth–rate model and *E. coli* oxygen–availability model. Pathway enrichment of *E. coli* models. Pathways are ordered by increasing Benjamini—Hochberg (BH)–adjusted P–value. Horizontal position indicates log_2_ fold enrichment, dot area is proportional to the number of unique selected reactions assigned to each pathway, and colour represents −log_10_(*P*_BH_), where *P*_BH_ is the BH-adjusted *P*-value. Fold enrichment compares the proportion of selected reactions assigned to a pathway with the corresponding proportion in the fitted-reaction background. A small dot can therefore indicate strong enrichment when the pathway is uncommon in the background. P–values describe reaction–level over–representation, with BH correction across all tested component—pathway combinations. Asterisks indicate adjusted P < 0.05 (*), < 0.01 (**), and < 0.001 (***). (A) High–level pathways for component 1 of *E. coli* Growth model. Pathways were showed in a certain order, where absent pathways in each component were skipped. (B) High–level pathways for component 2 of *E. coli* growth model. Pathways were showed in a certain order, where absent pathways in each component were skipped. (C) High–level pathways for component 1 of *E. coli* O2 availability model. Pathways were showed in a certain order, where absent pathways in each component were skipped. (D) Flux redistribution of *E. coli* oxygen-availability model. Bars and numerical labels show mean net fluxes under oxygen-available (blue) and oxygen-limited (purple) conditions. Error bars represent the 2.5th–97.5th percentiles of sampled fluxes, not confidence intervals.

Complementary lower–level pathway boxplots showed prominent absolute loadings for glycolysis/gluconeogenesis and exchange/transport reactions in growth-rate component 1 (Supplementary Figure 2A). Among the selected top-100 reaction features, component 1 included annotations on biomass/maintenance, oxidative phosphorylation, and carbon-fixation, while component 2 included reactions associated with the biosynthesis of unsaturated fatty acids, fatty acid elongation, and fatty acid degradation (Supplementary Figures 2A and 2B). Amino acid-related annotations also differed between the selected reaction sets, including glycine, serine and threonine metabolism in component 1 and phenylalanine, tyrosine and tryptophan biosynthesis in component 2 (Supplementary Figures 2A and 2B).

For the oxygen-associated component, pathway enrichment highlighted central carbon and pyruvate metabolism (Figure 3C), while absolute-loading distributions showed prominent glycolytic, pyruvate-metabolism and exchange/transport reactions (Supplementary Figure 2C). Comparison of condition-specific sampled fluxes showed increased formate, ethanol and acetate secretion alongside reduced respiratory flux, supporting a shift toward fermentative metabolism under fully anaerobic condition (Figure 3D).

### Partial fusion in Coupled PARAFAC resolves shared condition-dependent and organism-specific metabolic responses in the *L. plantarum*–*S. cerevisiae* SynCom

Having shown that PARAFAC can capture condition-associated metabolic structure in a single organism, we next applied coupled modelling to examine co-culturing responses in the *L. plantarum*-*S. cerevisiae* SynCom (Figure 4A). Coupled PARAFAC models (see Section “Coupled PARAFAC”), including structured data fusion (SDF) and partial SDF (pSDF) models, achieved near-complete reconstruction of coupled models with two components, while a dramatic reduction in objective-function value (fval) (Eq. (10)) was observed from one-component models to two-component models (Figures 4B and 4C; Table S1)). However, pSDF showed lower TC (Eq. (6)) than the fully coupled SDF model at rank two, particularly for the *S. cerevisiae* tensor (Figure 4D; Table S1)), indicating that allowing an additional organism-specific component in the partially coupled condition mode largely reduced colinearity between components and thereby lowered the risk of model degeneracy. In contrast, the increase in TC (Eq. (6)) for three-component models suggested redundancy between components. We therefore selected the two-component pSDF model.

**Figure 4:**
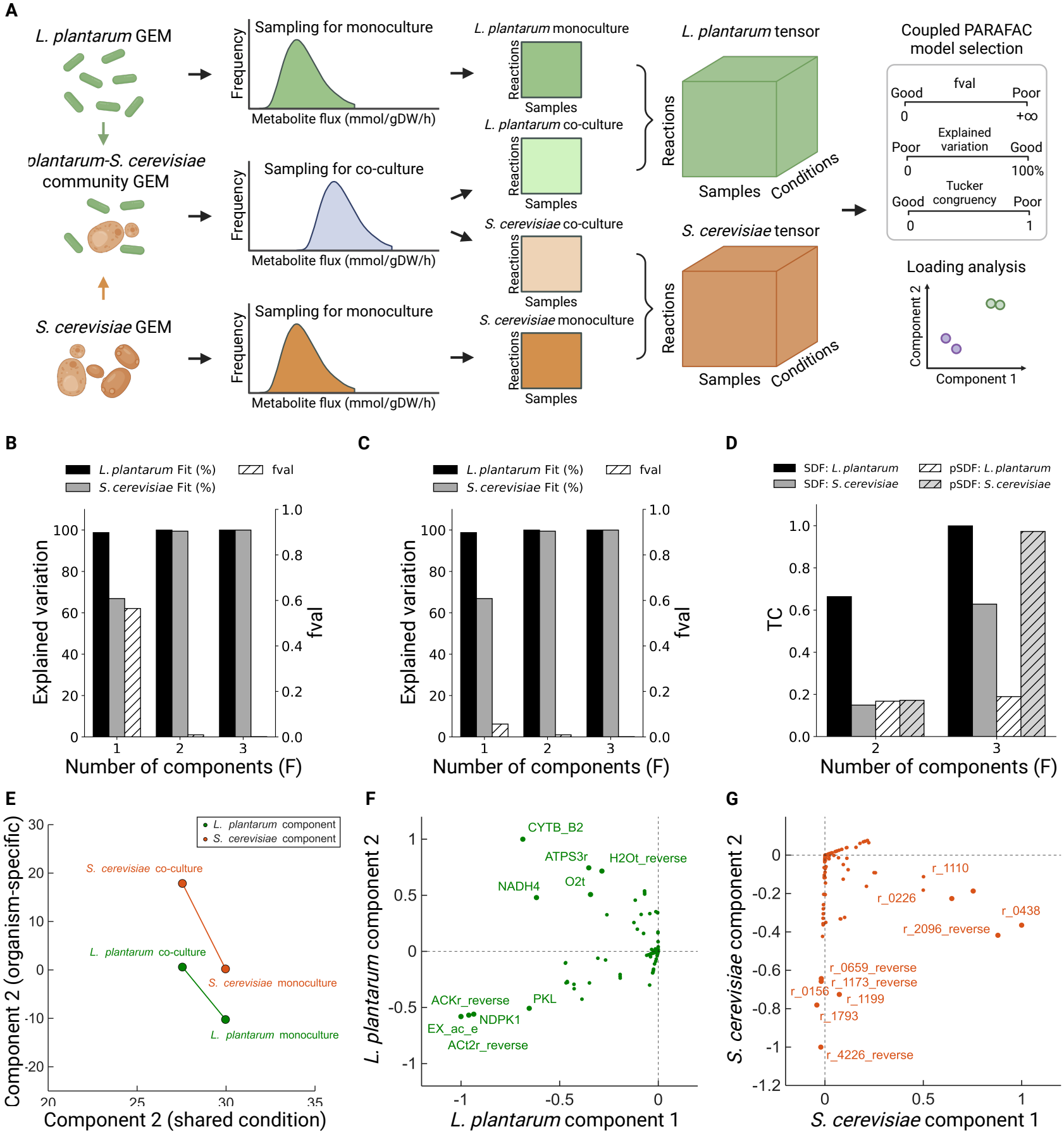
Coupled PARAFAC model selection and loading interpretation of the *Lactobacillus plantarum*–*Saccharomyces cerevisiae* flux-sampling tensors. (A) Graphical overview of constructing multiway data for the *L. plantarum*-*S. cerevisiae* synthtic community. Monoculture and co-culture flux samples are generated separately for *L. plantarum* and *S. cerevisiae* GEMs. For each organism, reaction × sample matrices from monoculture and co-culture simulations are combined along the condition mode to construct organism-specific three-way tensors for Coupled PARAFAC modelling. (B and C) Model-selection results for SDF (B) and pSDF (C) models with one to three components. Explained variation (EV) (4) is shown separately for the *L. plantarum* and *S. cerevisiae* tensors, with the nonlinear least-squares objective value (fval) (10) shown on the secondary axis. (D) Tucker congruency (TC) (8) for candidate two- and three-component SDF and pSDF models. (E) Condition-mode loadings of the selected two-component pSDF model. Component 1 represents the shared condition response, whereas Component 2 captures organism-specific responses. (F and G) Reaction-mode loadings for the *L. plantarum* (896 reactions after filtering zero-flux reactions) (F) and *S. cerevisiae* (4824 reactions after filtering zero-flux reactions) (G) tensors. Reactions farthest from the origin contribute most strongly to the component structure; the shown top 10 reactions were ranked by absolute loading values.

With the selected two-component pSDF model, we further analysed loadings of each dimension of the model. The model captured a shared condition profile that consistently separated monoculture from co-culture in both organisms (Figure 4E). This shows that the transition to co-culture imposed a coordinated condition-dependent shift across the SynCom. For the only mode (i.e., the condition mode) containing a shared component, component 1 (shared condition) separated monoculture from co-culture in both organisms, while component 2 (organism-specific) further distinguished the two conditions within each species (Figure 4E). The corresponding reaction loadings were species-specific. In *L. plantarum*, prominent loadings were distributed in two different directions in the two-component space, with energy metabolism in one direction and central carbon metabolism in another direction (Figure 4F) (Lists of top 100 reactions of each component is available in Supplementary files 3 and 4). The model indicated a metabolic rearrangement when in co-culture so that there is a distinct behaviour when the organism is in isolation or in the co-culture. Specifically, variation in energy generation was partly decoupled from changes in carbon processing, suggesting that *L. plantarum* adjusted these metabolic functions differently to the co-culturing. In *S. cerevisiae*, the largest loadings involved a distinct set of yeast reactions, including amino acid metabolism such as glycine secretion (labeled as reaction “r_1173_reverse”), glutamine uptake (labeled as reaction “r_1199”), formate uptake (labeled as reaction “r_1793”) reactions and alanine biosynthesis (labeled as reactions “r_0156” and “r_4226_reverse”) reactions distributed along component 2, while energy metabolism distributed along component 1. (Figure 4G) (Lists of top 100 reactions of each component is available in Supplementary files 5 and 6)). This implied that the response of *S. cerevisiae* to co-culturing also involved different types of metabolic change. It is interesting that energy metabolism contributed along one direction for both organisms, while *L. plantarum* had stronger metabolic response in central carbon metabolism and *S. cerevisiae* had stronger metabolic response in amino acid metabolism in another direction (Figures 4F and 4G).

These results show that pSDF separates two types of co-culturing-associated variation. The coupled PARAFAC model represented one component using a common condition-loading profile for *L. plantarum* and *S. cerevisiae* (Figure 4F), while allowing organism-specific reaction and sample loadings (Figure 4G). The shared component therefore linked different reaction patterns in the two organisms through a weighting of monoculture and co-culture conditions, but did not imply identical reaction-level flux changes. This distinction also highlights the difference between SDF and pSDF. In fully coupled SDF, the coupled datasets are forced to share the same corresponding condition profiles. Compared to pSDF, it allows only part of condition profiles to be shared, and retains organism-specific profiles. This eventually led to a better model performance in pSDF.

In the fully coupled SDF model, this sharing constraint applies to all corresponding condition profiles. In pSDF, only part of condition profiles are shared, allowing a common pattern across monoculture and co-culture to coexist with additional organism-specific patterns.

### Pathway-level metabolic responses indicate candidate amino acids cross-feeding in the *L. plantarum*–*S. cerevisiae* SynCom

The biological interpretability of the selected two-component pSDF model was further examined through pathway enrichment analysis. Pathways and reactions with high model loadings were analyzed to characterize how each community member responded to co-culturing. Reaction loadings were subsequently aggregated at the pathway level for each organism and for each of the two fitted components.

For *L. plantarum*, both components showed enrichment of the pentose phosphate pathway, glycolysis/gluconeogenesis, oxidative phosphorylation and lysine biosynthesis, highlighting central carbon, energy and amino acid metabolism (Figures 5A and 5B). Component 2 additionally showed enrichment of glycine, serine and threonine metabolism. For *S. cerevisiae*, component 1 was characterized by enrichment of glycolysis/gluconeogenesis, the citrate cycle and oxidative phosphorylation, together with alanine, aspartate and glutamate metabolism (Figure 5C). Component 2 featured the pentose phosphate pathway, phenylalanine, tyrosine and tryptophan biosynthesis, and glycine, serine and threonine metabolism. (Figure 5D). These profiles highlight common central carbon functions and distinct amino acid-related metabolic signatures across the two organisms within the SynCom.

**Figure 5:**
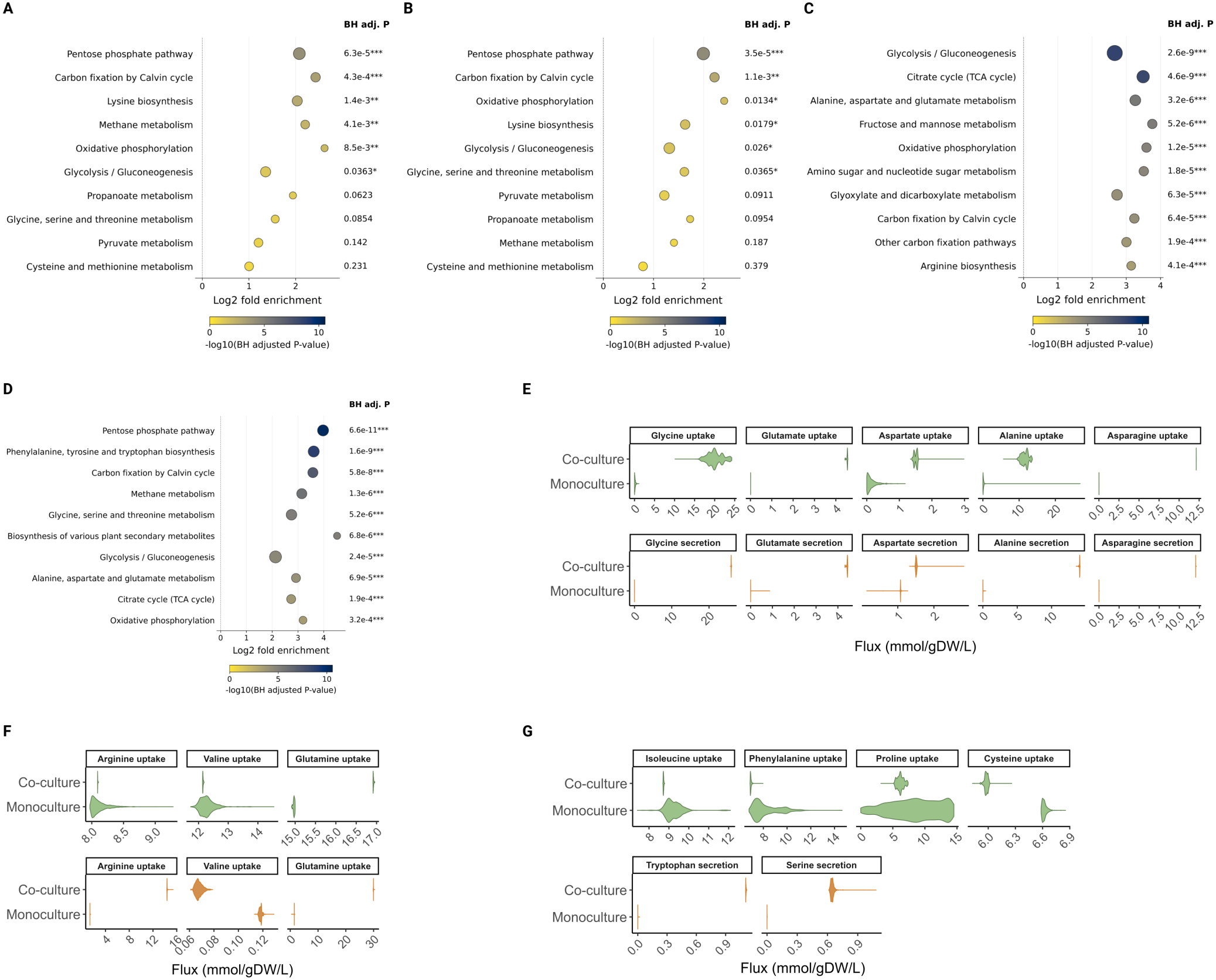
Metabolic pathway analysis for the *L. plantarum*-*S. cerevisiae* SynCom model. (A-D) Pathway enrichment of *L. plantarum* in Component 1 (A) and Component 2 (B), respectively; and Pathway enrichment of *S. cerevisiae* in Component 1 (C) and Component 2 (D), respectively. Pathways are ordered by increasing Benjamini—Hochberg (BH)–adjusted P–value. Horizontal position indicates log_2_ fold enrichment, dot area is proportional to the number of unique selected reactions assigned to each pathway, and colour represents — log_10_(*P*_BH_), where *P*_BH_ is the BH-adjusted *P*-value. Fold enrichment compares the proportion of selected reactions assigned to a pathway with the corresponding proportion in the fitted-reaction background. A small dot can therefore indicate strong enrichment when the pathway is uncommon in the background. P–values describe reaction–level over–representation, with BH correction across all tested component—pathway combinations. Asterisks indicate adjusted P < 0.05 (*), < 0.01 (**), and < 0.001 (***). (E) Flux distribution of top-ranked transport reactions of potentially cross-fed amino acids in *L. plantarum* (green) and *S. cerevisiae* (orange). (F) Flux distribution of top-ranked transport reactions of parallel responded amino acids in *L. plantarum* (green) and *S. cerevisiae* (orange). (G) Flux distribution of top-ranked transport reactions of orthogonal responded amino acids in *L. plantarum* (green) and *S. cerevisiae* (orange).

To examine the amino acid-associated reactions contributing to these patterns, we compared the amino acid uptake and secretion fluxes of the top-ranked reactions between monoculture and SynCom for each community member. We first observed that there were five amino acid, including glycine, glutamate, aspartate, alanine, and asparagine, with higher uptake from *L. plantarum* and corresponded higher secretion from *S. cerevisiae* with highly similar flux values in the co-culture (Figure 5E). This indicated that these five amino acids were potentailly cross-fed between the two organisms in the co-culture, which supports our understanding of the *L. plantarum*-*S. cerevisiae* cross-feeding system, though under a different medium composition^11^. This showed that the pSDF model can infer potential amino acid-mediated metabolic cross-feeding between microbial species in the co-culture. Besides, arginine, valine, and glutamine uptake reactions appeared in the top-ranked reactions from both community member, but they had different flux values and distinct responses to the co-culturing (Figure 5F). Moreover, there were another group of orthogonally responded amino aicd transport reactions from either *L. plantarum* or *S. cerevisiae* (Figure 5G). This response had less evidence to demonstrate any potential interactions or metabolic patterns, meaning that these amino acids did not considerably respond to the co-culturing (Figure 5G).

## DISCUSSION

### PARAFAC and coupled PARAFAC improved interpretability of flux data from metabolic models

In our results, we showed that PARAFAC and coupled PARAFAC can capture changes in metabolic flux patterns from both single species and coculture metabolic models. PARAFAC decompositions are essentially unique up to component scaling and permutation, and therefore do not suffer from the rotational ambiguity inherent to methods such as PCA. This uniqueness facilitates a more direct interpretation of the recovered components. We therefore highlight the potential of the combination of PARAFAC and metabolic models that we can increase the interpretability of flux data sampled from metabolic models. Previous efforts to improve the biological interpretation of flux data include principal elementary mode analysis (PEMA), which links a PCA-like representation of flux variation to elementary modes of the metabolic network^12^. Principal metabolic flux mode analysis (PMFA) combines PCA-based variance maximization with stoichiometric regularization to identify flux patterns that explain variation across samples while penalizing deviations from steady state^13^. Combining PARAFAC with flux sampling from the full feasible solution space defined by the metabolic model constraints enables characterization of metabolic variability without the costly enumeration, while explicitly preserving the multiway structure of the sampled flux data, which is not directly represented in the formulations of PEMA and PMFA.

### PARAFAC provided an biologically interpretable representation of multiway flux sampling data

PARAFAC models were assessed using statistical diagnostics for model selection and reliability^7 14 15^, and biological interpretability was considered separately to evaluate whether the resulting components could be meaningfully related to known metabolic functions. We first assessed the growth and oxygen-dependent metabolic responses of *E. coli*, showing that different conditions can be well-separated from the datasets (Figures 2C and 2F). Meanwhile, we observed that model complexity differed between the two datasets. The growth-rate dataset required two PARAFAC components to capture major variations, whereas a single component was sufficient to achieve an almost complete fit for the oxygen-availability dataset (Figures 2B and 2E; Table S1). Importantly, the smaller number of selected PARAFAC components for the oxygen-availability dataset cannot directly imply that oxygen availability exerted a weaker metabolic effect. Instead, it indicates that the oxygen-associated flux changes were more coordinated and could be represented by a single dominant latent metabolic pattern. In contrast, the growth-rate dataset suggested that growth-related flux responses contained at least two distinguishable sources of variation, such as lactate metabolism and respiration and associated transport (Figure 2D).

Increasing growth rate affected several interconnected processes simultaneously, including central carbon metabolism, energy generation, biomass precursor synthesis, and the redistribution of flux between central and peripheral metabolic pathways (Figures 3A and 3B). Such growth-associated changes were also observed in *E. coli* in previous research^16^. The analysis further indicated that increasing the growth rate of *E. coli* improved the efficiency of carbon-use for biomass production, reducing carbon flux through energy-generating respiratory pathways^16^. This matches our pathway analysis where oxidative phosphorylation, glycolysis / gluconeogenesis, and biomass/maintenance contributed considerable different in component 1 and 2, while biomass / maintenance only contributed to the component 1 (Figures 3D and 3E). This further suggests that growth-rate-associated flux variation was not described by a single proportional shift across all reactions. Instead, different reaction groups showed distinct patterns of contributions, leading to more than one dominant axis of variation and supporting the selection of a two-component PARAFAC model (Figures 3D and 3E).

The presence or absence of oxygen appeared to drive a single coordinated metabolic shift. The transition between aerobic and oxygen-limited conditions reflected a common restructuring of respiratory activity, glycolysis activity, and fermentation-associated fluxes (Figure 2G), which supports our basic understanding of aerobic-anaerobic metabolic changes in *E. coli* ^17 18^. This component may capture the coupled transition between respiratory metabolism and alternative pathways involved in redox balancing and fermentation under oxygen limitation. These findings demonstrate that PARAFAC can decompose complex multiway microbial data into a small number of biologically interpretable latent patterns, thereby linking microbial features to the experimental conditions, samples, or biological contexts in which coordinated responses arise.

### Biologically informed data fusion and model selection in pSDF

After demonstrating that PARAFAC can capture condition-dependent metabolic variation within a single tensor, we next asked whether related tensors from different organisms can be analysed in a linked manner. This shift from one-tensor PARAFAC to coupled PARAFAC was motivated by the biological structure of the SynCom dataset, where *L. plantarum* and *S. cerevisiae* were measured under comparable monoculture and SynCom conditions. In this scenario, the modelling question is not only whether each organism shows condition-dependent flux variation, but also whether part of this variation is shared across organisms or remains organism specific. Therefore, the choice between PARAFAC, SDF, and pSDF should be guided by the biological question being asked, while also supporting model diagnostics (Figure 6).

**Figure 6:**
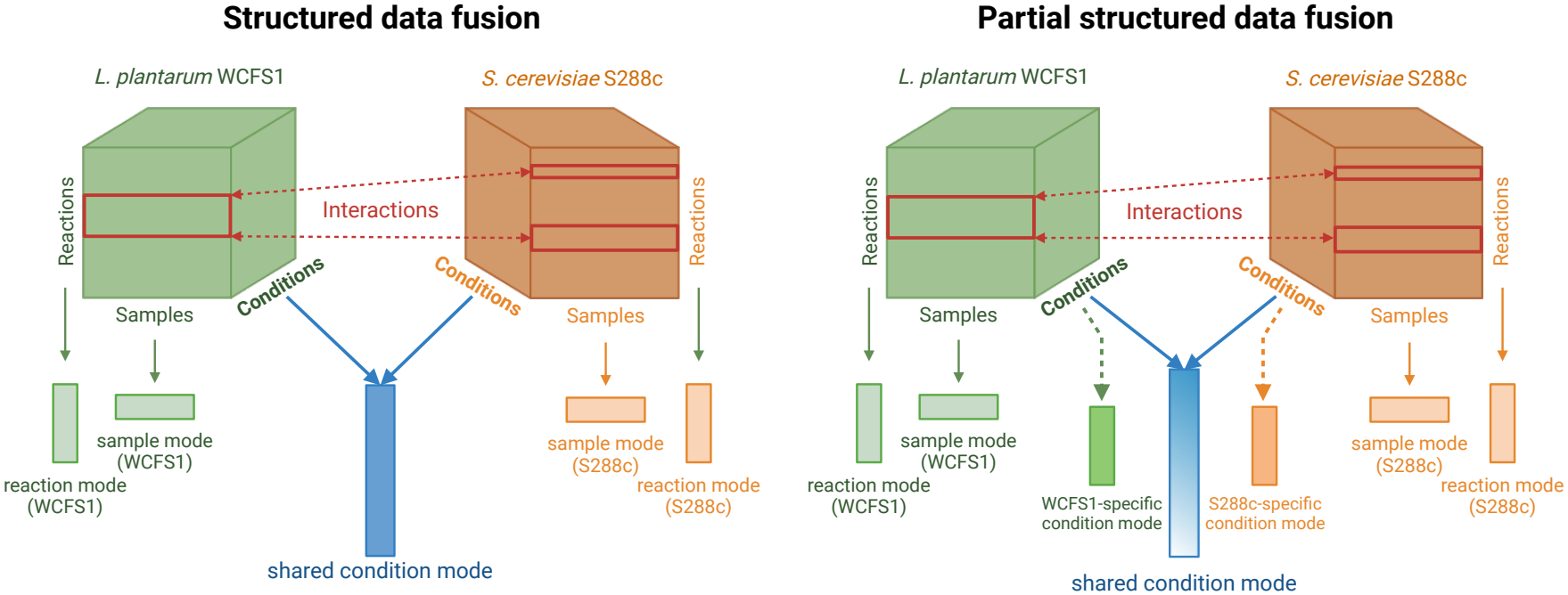
Overview of the PARAFAC and data-fusion framework for interpreting metabolic flux-sampling data from genome-scale metabolic models. Graphical overview of the Coupled PARAFAC for the resulting tensors from *L. plantarum* and *S. cerevisiae* datasets. In structured data fusion (SDF), the complete condition-mode component structure is shared between the two organisms. In partial SDF, only part of the condition-mode structure is shared, enabling common and organism-specific condition responses to be distinguished. Candidate coupled models are evaluated by model diagnostics before interpretation of the component loadings.

We defined the coupled condition mode as the main link between the two organism-specific tensors, reflecting the transition from monoculture to co-culture. However, in our two-component SDF model, we observed considerable model degeneracy with TC (8) of *L. plantarum* over 0.65, which was significantly higher than TC of *L. plantarum* of the two-component pSDF model (Figure 4D; Table S1). The model diagnostics indicated that latent condition responses could not be assumed to be common between organisms, which is commonly seen in microbial communities that species respond differently to co-culture compared with monocultures. For example, metabolic responses of bacteria in monocultures are different from in co-cultures at the transcriptional level^19 20^. Different types of SynCom (competitive or commensal) were reported to have significantly different metabolic responses^21^. Nonetheless, the choice between SDF and pSDF should not rely solely on biological hypotheses before modelling. When SDF and pSDF provide comparable reconstruction fit and TC values, the more parsimonious SDF model will be preferred because the additional flexibility of pSDF does not yield a meaningful improvement in model performance. This choice can avoid introducing a tensor-specific latent structure that is not sufficiently supported by the data.

In our case, we used a partially coupled model with one shared condition component and one organism-specific component for each species, because this model achieved high explained variation (4) for both organisms and low TC (8) between components (Table S1), indicating that the extracted components were descriptive and non-degenerate. The shared condition component represents a condition-associated response common to both organisms, while the organism-specific components can capture species-specific flux variation not explained by the shared condition pattern. The analysis of their metabolic shifts was then used to further investigate candidate metabolic interactions between the two organisms (Figures 5E, 5F, and 5G). Several high-loading reactions in component-associated reaction lists (Supplementary file 7) were linked to amino acid metabolism that have been implicated in metabolic exchange between yeast and lactic acid bacteria in related SynCom systems^11^.

The pSDF formulation loosed the constraint that all latent condition structure are shared, while reflecting biological expectation that co-culturing induces both coordinated community–level responses and organism-specific metabolic adaptations. Such a structure is particularly appropriate to analyze cross-feeding communities in which both organisms experience the same ecological transition, but may respond through distinct physiological and metabolic strategies. Previous studies of microbial SynComs have shown that the transition from monoculture to co-culture can induce broad shifts in gene expression, metabolite production, nutrient use, and stress-related physiology, reflecting both direct interspecies interactions and indirect changes in the shared environment^11 20 22 23 21^. These studies typically identify interaction-associated changes through pairwise comparisons, differential expression analysis, pathway enrichment, or PCA. Although these approaches have provided important biological insights, they usually evaluate organisms, samples, or conditions separately and require further interpretations, rather than being modelled explicitly within one multiway modelling framework.

Our SynCom analysis illustrates how biologically informed pSDF can distinguish coordinated community–level responses from organism-specific metabolic adaptations, providing a general framework for interrogating linked multiway microbial datasets in which shared environmental, temporal, or interaction-associated variation is expected. Meanwhile, these interpretations should be considered in light of the metabolic models used to generate the flux-sampling data, as they remain approximations that depend on reaction coverage, annotation quality, and imposed constraints. Thus, the extracted latent components should be interpreted as model-derived patterns of coordinated variation rather than validated biological mechanisms. Their main value here is to demonstrate how multiway analysis can organize complex microbial flux data and generate testable hypotheses about metabolic responses and potential interaction-associated processes.

### Applications of the framework for broad range of biological datasets

The multiway modelling framework shown in this study is not limited to flux-sampling outputs or to two-member synthetic communities. Modern microbial studies generate increasingly complex datasets, in which measurements are collected across organisms, molecular features, samples, experimental conditions, time points, host states, or environmental gradients^24 9 25 26^. The structure of these datasets is often naturally multi-way that not only represents technical features of the experimental design, but also biologically meaningful variations. However, these dimensions are often collapsed to accommodate conventional two-way methods. For example, longitudinal abundance or transcriptomic datasets commonly combine replicate and time dimensions into a single sample axis before PCA or clustering, with temporal and replicate information retained only as plotting labels. This representation does not explicitly model the relationships among these experimental dimensions and may obscure coordinated temporal, condition-specific, or replicate-dependent variation^27 28 29^.

PARAFAC can provide an interpretable component-based representation when these dimensions are measured within a single coherent dataset, whereas SDF and pSDF are particularly suitable when multiple linked datasets contain complementary but partially distinct sources of variation. For instance, coupled models could relate species-resolved meta-genomic, -proteomic, -transcriptomic and metabolomic data collected across time or measurements, while preserving data-type-specific features^30^. Similarly, the coupling structure can be adapted to the biological question: time-mode coupling may identify coordinated temporal responses^9^; condition-mode coupling may reveal common responses to nutrient, drug, or environmental impacts^31^; and sample- or host-mode coupling may identify microbial patterns associated with disease state, treatment response, or host physiology^32 33^.

Importantly, these shared components in Coupled PARAFAC models should be interpreted as reproducible statistical structures across linked datasets but not as direct evidence of a specific causal mechanism. Their biological meaning should be evaluated alongside complementary measurements and experimental validation. By explicitly separating common patterns from dataset-specific variation, the framework can support a more integrated interpretation of complex microbial systems while retaining the feature–level resolution needed to generate testable biological hypotheses.

## Resource Availability

### Lead contact

Further information and requests for resources should be directed to and will be fulfilled by the lead contact, Edoardo Saccenti

### Materials availability

This study did not generate new, unique reagents.

### Data and code availability

All code for the modelling framework with minimal examples is provided in our Git repository (https://gitlab.com/wurssb/Modelling/parafac-gem).

## Acknowledgments

This work was supported by internal funding, computational resources, and technical assistance provided by the Laboratory of Systems and Synthetic Biology at Wageningen University & Research. Pieter Candry acknowledges funding by the Dutch Research Council (NWO) as a NWO Veni TTW grant under grant ID 21027 (https://doi.org/10.61686/PCUSY39070)

## Author contributions

Zhongyuan Lu conceptualized the study, designed methodology, performed formal analysis, and wrote the initial draft. Edoardo Saccenti and Pieter Candry conceptualized the study, guided the experimental design and modelling. Maria Suarez Diez conceptualized the study, particularly the application of PARAFAC to interpret flux sampling data from genome-scale metabolic models. All authors contributed to writing and reviewing the manuscript.

## METHODS

### Genome scale metabolic modelling

#### Single-species GEM of *E.coli*

The *E. coli* model iJO1366^34^ (with 2583 reactions) was downloaded from BiGG database^35^. Model simulations were performed using default medium components, representing growth on glucose in minimal medium.

Uptake of glucose was limited to 10 mmol/gDW/h by setting the lower bound of the corresponding exchange reaction (EX_glc__D_e) to −10 mmol/gDW/h. Aerobic or anaerobic growth was simulated by setting the lower bound of the oxygen exchange reactions (Ex_o2) to −1000 (oxic) or 0 (anoxic).

To ensure the comparability of metabolic fluxes in the model for PARAFAC, we converted the original iJO1366 model to an irreversible model (with 3219 reactions), ensuring all reactions have positive fluxes (Details are available in our Git repository: https://gitlab.com/wurssb/Modelling/parafac-gem). Next, we added parsimonious flux balance analysis (pFBA)^36^ constraints to minimize total flux of the irreversible iJO1366 model for biological context. Then, we performed adaptive sampling^4^ with ACHRSampler^37^ and 10000 samples on the pFBA constrained irreversible iJO1366 model to obtain its metabolic flux distributions. For the growth rate dataset, we sampled metabolic fluxes from the model under three different growth rates (0.1, 0.5, and 0.9 *h^−^*^1^), for which unlimited oxygen availability was assumed. For the oxygen availability dataset, we sampled metabolic fluxes from the model under aerobic or anaerobic condition with the same growth rates. The full medium components and constraints are provided in (Supplementary file 8).

#### Community GEM of the co-culture of *L. plantarum* and *S. cerevisiae*

The *L. plantarum* WCFS1 model iBT721 was downloaded from BioModels. The *S. cerevisiae* S288c Yeast-GEM model was retrieved from previous study^38^. The community GEM of *L. plantarum* WCFS1 (with 778 reactions) and *S. cerevisiae* S288c (with 4131 reactions) was generated by the combination of single species models iBT721 and Yeast-GEM, respectively. Because the namespace of the extracellular metabolites were different, 71 metabolite IDs were changed for community modelling. The resulting community model contains 4873 reactions, 3399 metabolites, and 17 compartments. Community modelling used community FBA (cFBA)^39^ with compartmentalization approach where each species is considered as an individual intracellular compartment while sharing an extracellular compartment for medium and metabolites exchange^40^.

We set the same rich-level medium components that allows both individual models and the community model to have growth rate at 0.2 *h^−^*^1 41^. The growth rate was chosen from a *L. plantarum*-*S. cerevisiae* SynCom. Noting that the setting of equal growth by cFBA was used as the case study in this paper, but asymmetric growth is also allowed with other tools such as MICOM^42 43^. Two individual models of *L. plantarum* WCFS1 and *S. cerevisiae* S288c and their community model were converted to irreversible models (*L. plantarum* WCFS1, 1097 reactions; *S. cerevisiae* S288c, 5826 reactions; the SynCom, 6851 reactions) followed by pFBA constraints^36^ and adaptive sampling^4^ with ACHRSampler^37^ for 10000 samples on each model to obtain flux distributions of monocultures and the co-culture.

### PARAFAC model

Parallel factor analysis (PARAFAC)^5^, developed also under the name CANDECOMP (canonical decomposition)^6^, is a method to decompose an *N*-way data set **<u>X</u>** (i.e. a data set of dimension *I*_1_ × *I*_2_ × · · · × *I_N_*) into a set of multilinear components.

PARAFAC can be regarded as an *N*-way generalization of bilinear Principal Component Analysis (PCA): whereas each PCA component is defined by a score vector and a loading vector, the PARAFAC model is defined by *N* loading matrices, one per way, with each component corresponding to one column in each of these matrices. Note that in PARAFAC there is, in practice, no distinction between loadings and scores, because they are treated numerically in the same way^7^

The terms *way* and *mode* are often used interchangeably in the multiway literature. A more precise distinction^8,44^ is that *Way* describes the array itself: an *N*-way array (equivalently, an *N*th-order tensor) requires *N* independent indices (*I*_1_, *I*_2_, …, *I_N_*) to individuate a single element. Therefore, “way” refers to the overall dimensionality of the data structure **<u>X</u>**. *Mode*, by contrast, refers to one particular dimension (i.e., one index) of that array. A three-way array thus has three modes (mode 1, mode 2, mode 3), which are often named according to what they represent (referring to the *E. coli* example: growth condition mode, reaction mode, sampling model), and each mode is associated with its own loading matrix in the PARAFAC model.

For a three-way array **<u>X</u>** of dimensions *I × J × K*, a PARAFAC model with *F* components is defined by three loading matrices, **A** (*I × F*), **B** (*J × F*) and **C** (*K × F*), with elements *a_if_*, *b_jf_* and *c_kf_*. Element-wise, the model is

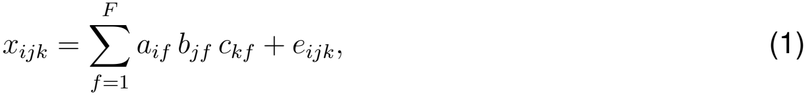

where *e_ijk_* is the residual (unmodeled) part of element *x_ijk_*. Equivalently, the array can be written as the sum of *F* outer (tensor) products of the corresponding columns of **A**, **B** and **C**,

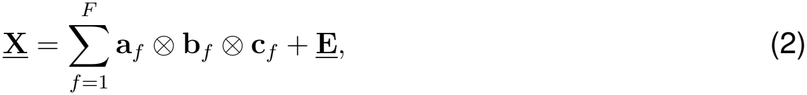

where **a***_f_*, **b***_f_* and **c***_f_* denote the *f*-th columns of **A**, **B** and **C**, respectively, and **<u>E</u>** is the array of residuals. Both formulations are easily generalizable to the *N >* 3 case.

#### Model fitting

The model parameters are estimated by minimizing the sum of squared residuals,

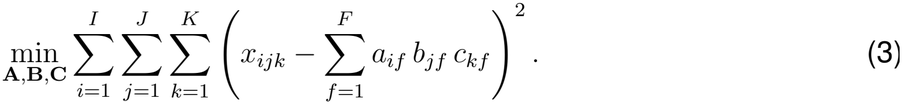

using an alternating least squares (ALS) algorithm. After initializing two of the three loading matrices, the array is unfolded and the remaining matrix is estimated by least-squares regression conditional on the other two; this is repeated cyclically for **A**, **B** and **C** until the change in fit (or in the loadings) between iterations becomes negligible. Each ALS update is guaranteed not to increase the residual sum of squares, so the algorithm converges monotonically, typically to the global least-squares solution for well-behaved data, although convergence can require many iterations.

#### Model selection

In PARAFAC, like in PCA and in all other component models, a critical step is the selection of the optimal number of components *F*. Although optimality is a loosely defined concept^45^ and depends on the context in which the model is developed, here the number of components is sought that allows the modelling of systematic variation in the data (i.e., biological information of interest) while excluding noise. Many approaches have been proposed for this task (see^7,46^). For the purpose of this study, the optimal number of components *F* was determined by considering several metrics, namely the model fit, quantified as explained variation (EV), the core consistency (CC), and Tucker’s congruence coefficient (*ϕ*).

*Model fit*. For a PARAFAC model fitted on **<u>X</u>** with *F* components, explained variation was calculated as

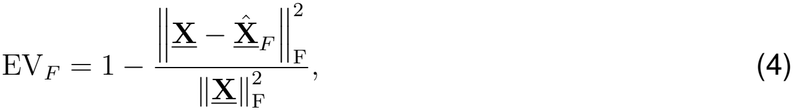

where ‖·‖_F_ denotes the Frobenius norm and **X̲̂***_F_* is the reconstruction obtained from the rank-*F* model. Higher explained variation indicates greater appropriateness of the *F*-component PARAFAC model for describing the variation in **<u>X</u>**.

*Core Consistency Diagnostic, CORCONDIA*. This index is used to assess whether the selected number of components *F* is appropriate to explain the data^47^. The basic idea is to fit an *F*-component PARAFAC model to **<u>X</u>** and then fit a Tucker3 model^48^ – of which PARAFAC is a constrained special case, and which therefore achieves a fit at least as good^7^ – to the same **<u>X</u>**, using the loading matrices obtained from the PARAFAC fit. The resulting Tucker3 core array **<u>G</u>** (which quantifies the extent to which the fitted components interact across modes) is then compared to the ideal PARAFAC target: a superdiagonal array **<u>S</u>** with ones on the superdiagonal and zeros elsewhere. If PARAFAC has been fitted with the appropriate number of components *F*, **<u>G</u>** will have off-diagonal terms near zero, making it essentially superdiagonal. If *F* is not appropriate (or if **<u>X</u>** is not in fact multilinear), the estimated core **<u>G</u>** will contain substantial nonzero off-diagonal terms. For a PARAFAC model with *F* components, the CORCONDIA value CC(*F*) is given by

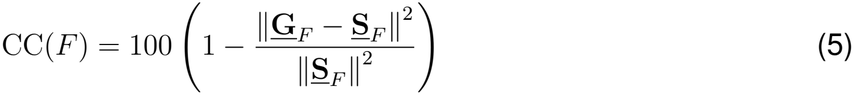

A CORCONDIA value CC(*F*) close to 100 indicates that the fitted model is highly consistent with an *F*-component PARAFAC structure and that including Tucker-type cross-component interactions would provide little additional improvement. Lower values indicate increasing departure from the ideal PARAFAC structure.

*Tucker’s congruence coefficient.* Tucker’s *ϕ*^49^ is used to assess the similarity of two loading vectors **u***_i_* and **u***_j_* in the loading matrix of a given mode *n*,

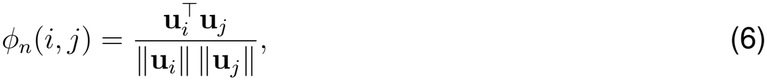

and assumes values between −1 and 1, with 1 indicating perfect equivalence and −1 indicating inversion of the loading patterns. A *ϕ* close to *±*1 between two columns of the same loading matrix signals near-collinearity between components, which is often a sign that two factors are degenerate or that the solution is poorly determined (see^14^ for further details). For an *N*-way model, the coefficient

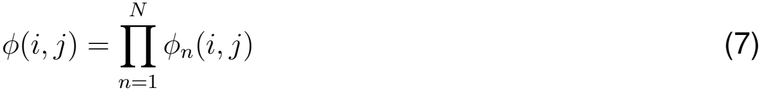

is calculated over all pairs *i > j*. Finally, the congruence index *TC* for the given model with *F* components is taken as

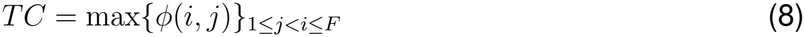

A *TC* value close to 0 indicates a well-determined (non-degenerate) model.

#### Coupled PARAFAC

Coupled Parallel Factor Analysis (Coupled PARAFAC) extends the conventional PARAFAC framework by simultaneously decomposing multiple tensors that share one or more common modes^10^. An example relevant to this paper is the modelling of a two-species synthetic community Figure 4A and Figure 6).

For instance if two data tensors **X***_d_*_=1_ and **X***_d_*_=2_ of dimensions *I × J*_1_ × *K*_1_ and *I × J*_2_ × *K*_2_ share the first mode (this have the same *I* variables in common as shared first mode), the classical PARAFAC model (2) can be extended to

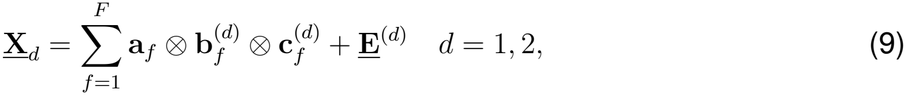

where the loading matrix **A** = [**a**_1_, **a**_2_, … **a***_f_*] for the first mode is forced to be identical across the tensors. Each individual tensor (Equation (9) can be extended to any number of tensors and/of shared modes) is modeled by standard PARAFAC: the only structure imposed is the mode sharing itself; the factors are otherwise unconstrained. This coupling structure assumes that each latent component has the same loading profile in the coupled mode across all tensors, while allowing the component-associated patterns in the remaining modes to differ between datasets. Therefore, this model is appropriate when a common underlying response is expected in one mode, but the variables and sampled observations associated with that response are dataset-specific. We used the structured data fusion (SDF) framework^10^, as implemented in Tensorlab^50^, to fit a coupled PARAFAC model in which the condition mode is shared across two data tensors.

In Coupled PARAFAC, models do not have CC (5) but the objective-function value (fval)^51^ returned by the nonlinear least-squares solver. For *D* coupled tensors, this objective function is defined as

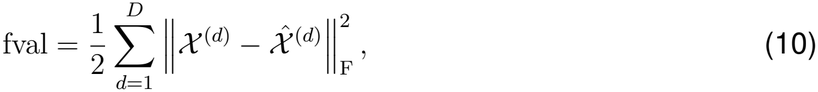

where *X*^(d)^ and *X̂*^(d)^ denote the observed and reconstructed tensors, respectively, and the squared Frobenius norm represents the sum of squared residuals across all tensor entries. Lower fval values indicate lower total coupled reconstruction error.

#### Partial structured data fusion

To distinguish metabolic responses conserved across organisms from organism-specific ones, we additionally employed a partially coupled decomposition, hereafter referred to as partial structured data fusion (pSDF). Unlike fully coupled SDF, in which all components share the same loading profile in the coupled mode, pSDF constrains only a subset of components to be shared across tensors, while the remaining components are left tensor-specific. This shared/unshared component structure follows the principle introduced by Acar et al. ^51^ in the context of structure-revealing coupled matrix and tensor factorization.

The loading matrix of the coupled mode in Equation (9) is partitioned into a shared part, common to both data tensors and in part that is specific to a given data tensor:

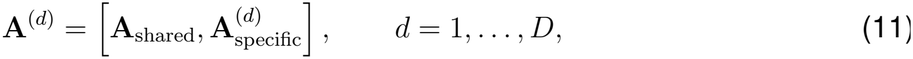

The model (9) extends to

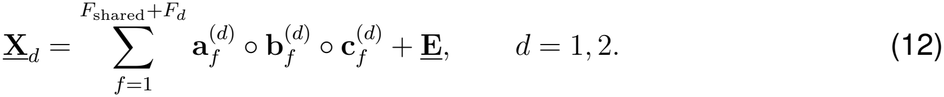

The tensor factorization was implemented here within the structured data fusion framework of Sorber et al. ^10^ to which we refer for more details on the fitting strategy. Models were selected and evaulated using the same tools used for the classical PARAFAC model described in Section Model selection

#### PARAFAC modelling of *Escherichia coli* metabolism

For the *Escherichia coli* analyses, flux-sampling outcomes generated from the iJO1366 genome-scale metabolic model were organised into separate three-way tensors for two independent cases: the growth-rate model and oxygen-availability model (Figure 2A). Zero-flux reactions were removed from both datasets to have 2583 and 2518 reactions for growth-rate model and oxygen-availability models, respectively. For the growth-rate dataset, the condition mode comprised three fixed growth-rate constraints of 0.1, 0.5, and 0.9 *h^−^*^1^. For the oxygen-availability dataset, the condition mode comprised aerobic and anaerobic simulations. The reaction mode contained the metabolic reactions represented in the iJO1366 model, whereas the sampled-flux mode represented individual feasible flux vectors obtained by flux sampling of the constrained solution space. Each tensor was represented as

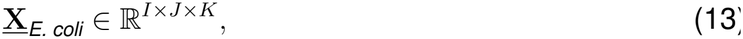

where *I*, *J*, and *K* denote experimental conditions, metabolic reactions, and sampled feasible flux vectors, respectively. Each tensor element *x_ijk_* represents the flux of reaction *j* in sampled flux vector *k* under experimental condition *i*.

Each *E. coli* tensor was mean-centred across the condition mode only. Specifically, for each reaction–sample combination, the mean flux across conditions was subtracted. This preprocessing retained condition-associated variation while preserving the original reaction-scale information across reactions and sampled flux vectors. The reaction mode was not independently scaled or normalised to retain the biological magnitude of reaction fluxes. Therefore, condition-mode scores describe how a component varies across growth-rate or oxygen conditions, whereas reaction-mode loadings identify the metabolic reactions that contribute most strongly to the corresponding condition-associated flux pattern. No model constraint was performed since we had all flux values to be positive.

### Coupled PARAFAC modelling of the SynCom

For the synthetic microbial community, flux sampling data for *L. plantarum* and *S. cerevisiae* were represented as two separate three-way tensors (Figure 4A). Zero-flux reactions and shared medium were removed from both datasets to have 896 and 4824 reactions for *L. plantarum* and *S. cerevisiae* models, respectively. It is noteworthy that the environmental fluxes of the community GEM modelled through cFBA had unit in mmol L^−1^ h^−1 52^, which was not consistent with the unit of individual *L. plantarum* and *S. cerevisiae* GEMs in mmol gDW^−1^ h^−1^. Thereofore, to ensure the comparability between datasets for modelling, we scaled all fluxes back to the unit mmol gDW^−1^ h^−1^ by dividing their total biomass (with unit gDW L^−1^) in an hour^41^. The modes corresponded to experimental condition, metabolic reaction, and sampled feasible flux vector. For each organism, the condition mode comprised two levels: monoculture and co-culture. As the two datasets were linked through a shared condition mode, dataset-specific centering and scaling were not performed prior to data fusion, to avoid disrupting biologically meaningful structure in the coupled model. No model constraint was performed since we had all flux values to be positive.

All coupled models were estimated in MATLAB using the Tensorlab structured data fusion framework and nonlinear least-squares optimisation. To prevent the fitting objective from being dominated by the tensor with the larger overall magnitude, tensor-specific weights were introduced based on the inverse squared Frobenius norms of the two datasets. For the LAB tensor *X*_1_ and yeast tensor *X*_2_, the initial weights were calculated as

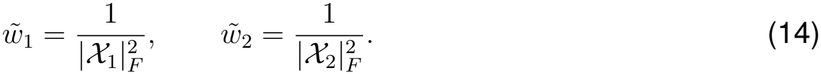

The weights were subsequently normalized to have a mean of one:

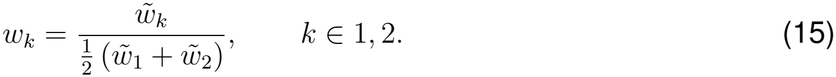

The weighted Coupled PARAFAC model was therefore estimated by minimizing

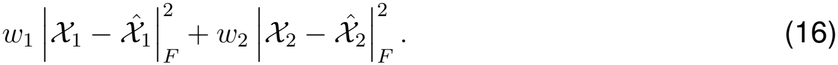

The optimisation used a maximum of 300 iterations, a maximum of 150 conjugate-gradient iterations, and convergence tolerances of 10^−10^ for both the parameter-change tolerance (TolX) and objective-function-change tolerance (TolFun). Model validity was checked before optimisation using the Tensorlab model-consistency function, explained variation (4), and TC between components (6).

### Metabolic pathway annotation and enrichment analysis

Reactions in the *E. coli* iJO1366, Yeast9, and *L. plantarum* WCFS1 GEMs were mapped to KEGG metabolic pathways using archived KEGG PATHWAY and BRITE references (br08901). Memberships were derived from SBML KEGG pathway identifiers, KEGG reaction–pathway links, and organism-specific KEGG gene–pathway links for genes in model gene–protein–reaction rules (eco, sce, and lpl, respectively). All supported memberships were retained, with evidence recorded for each reaction–pathway association. Global and overview maps, non-metabolic maps, and assignments supported only by reaction names, EC numbers, subsystem labels, or compound overlap were excluded. Exchange, demand, sink, biomass, maintenance, and pseudoreactions were excluded; transport reactions were retained when supported by eligible metabolic pathway annotations.

For each fitted component, the 100 reaction entries with the largest absolute loadings were selected for pathway enrichment analysis. Forward and reverse entries representing the same model reaction were counted only once, while distinct model reactions in different cellular compartments were counted separately. Backgrounds comprised reactions retained after filtering of zero-flux reactions for each fit, restricted to those with eligible KEGG memberships. The resulting background contained 1,111 reactions for *E. coli* growth, 1,085 for oxygen limitation, 1,733 for yeast, and 338 for *L. plantarum*. Shared and species-specific components used the same background within each species. Selected reactions were intersected with the corresponding background without replacing excluded features.

Pathways containing at least five background reactions, but fewer than the complete background, were tested using one-sided Fisher’s exact tests, equivalent to hypergeometric upper-tail tests. Fold enrichment was calculated as

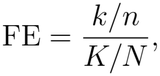

where *N* and *n* denote the eligible background and selected reaction counts, respectively, and *K* and *k* denote their corresponding pathway counts. Benjamini–Hochberg correction was applied jointly across all 450 pathway–component tests. Enrichment was defined by FE > 1 and a globally adjusted *P <* 0.05. The fitted backgrounds, enrichment evidence, and complete enrichment statistics are provided in Supplementary File 9.

#### Visualization

For interpretation of PARAFAC and Coupled PARAFAC results, condition-mode loadings were visualized using raw estimated factor values. Reactions with high loading values in the two-component reaction-loading space were highlighted as reactions that contributed strongly to the metabolic patterns represented by the corresponding components for each organism. The Benjamini–Hochberg correction included pathways with no selected hits before filtering results for visualization. For lower–level pathway visualization, reaction loadings were ranked according to their absolute raw values, in which the highest-ranking reactions and their corresponding sampled flux distributions were recorded separately for each organism and condition.

#### Software

All computational analyses were performed using MATLAB R2024b and Python 3.10.12. PARAFAC models were fitted in MATLAB using The N-way Toolbox 1.8.0.0. Advanced data fusion models were fitted in MATLAB using the Tensor toolbox 3.8 and Tensorlab toolbox (2016). Genome-scale metabolic modelling was performed using COBRApy 0.29.1 with the optlang Gurobi interface and Gurobi Optimizer in Python. Solver versions were recorded from the Python environment used for flux simulation and sampling. Data processing, reaction annotation, pathway-level summarization, model selection, and visualization were performed using custom MATLAB and Python scripts. Python analyses used standard scientific computing libraries, including NumPy 2.2.6, pandas 2.3.2, and Matplotlib 3.10.6.

## Supplementary figures, tables, and files

**Supplementary Figure 1:**
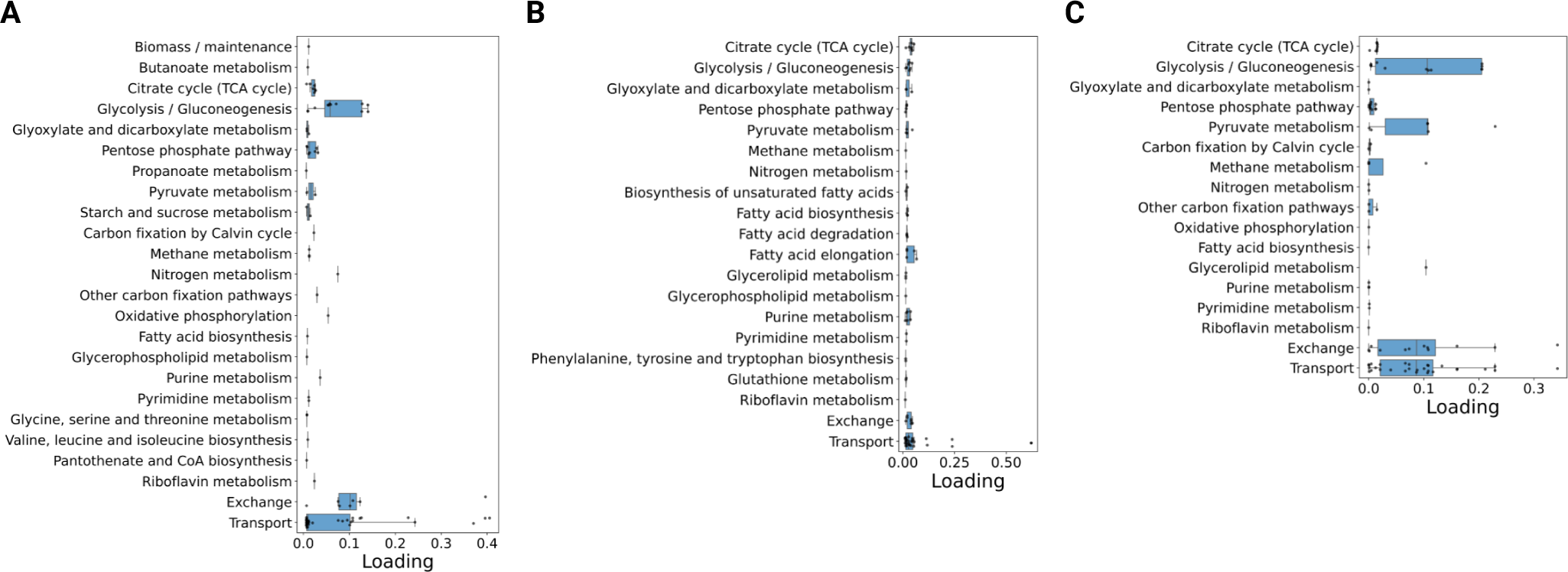
Lower level metabolic pathway analysis for *E. col* growth-rate model and oxygen-availability model. Lower level pathways for each component of *E. coli*. Pathways were showed in a certain order, where absent pathways in each component were skipped. (A) Lower–level pathways for component 1 of *E. coli* growth model. Pathways were showed in a certain order, where absent pathways in each component were skipped. (B) Lower–level pathways for component 2 of *E. coli* growth model. Pathways were showed in a certain order, where absent pathways in each component were skipped. (C) Lower–level pathways for component 1 of *E. coli* O2 availability model. Pathways were showed in a certain order, where absent pathways in each component were skipped.

**Supplementary Figure 2:**
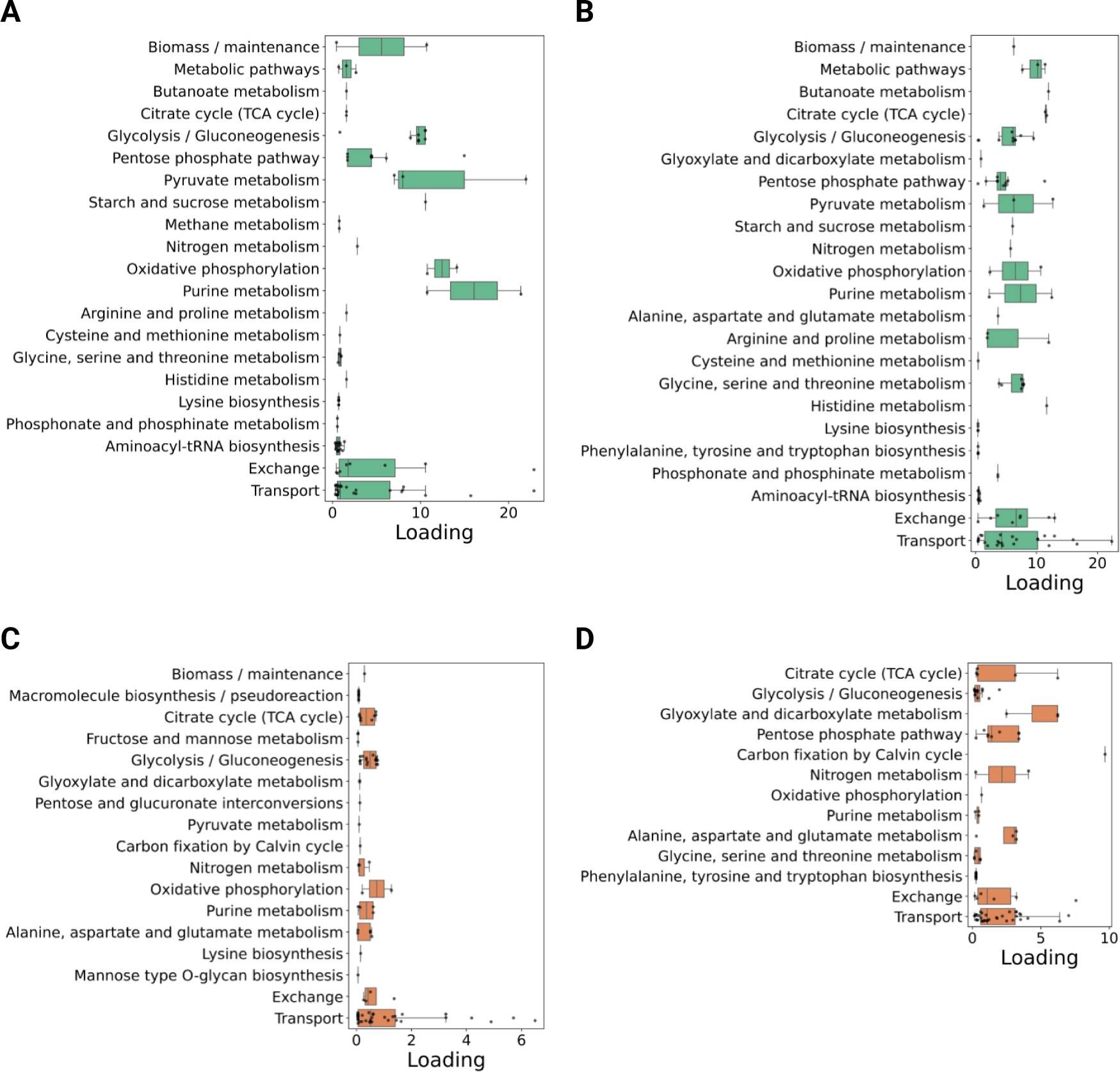
Lower level metabolic pathways of the *L. plantarum*-*S. cerevisiae* SynCom model components. Lower-level pathways for each component of the SynCom model. Pathways were showed in a certain order, where absent pathways in each component were skipped. (A) Lower–level pathways for component 1 (shared condition) of *L. plantarum*. Pathways were showed in a certain order, where absent pathways in each component were skipped. (B) Lower–level pathways for component 2 (organism specific) of *L. plantarum*. Pathways were showed in a certain order, where absent pathways in each component were skipped. (C) Lower–level pathways for component 1 (shared condition) of *S. cerevisiae*. Pathways were showed in a certain order, where absent pathways in each component were skipped. (D) Lower–level pathways for component 2 (organism specific) of *S. cerevisiae*. Pathways were showed in a certain order, where absent pathways in each component were skipped.

**Table S1:**
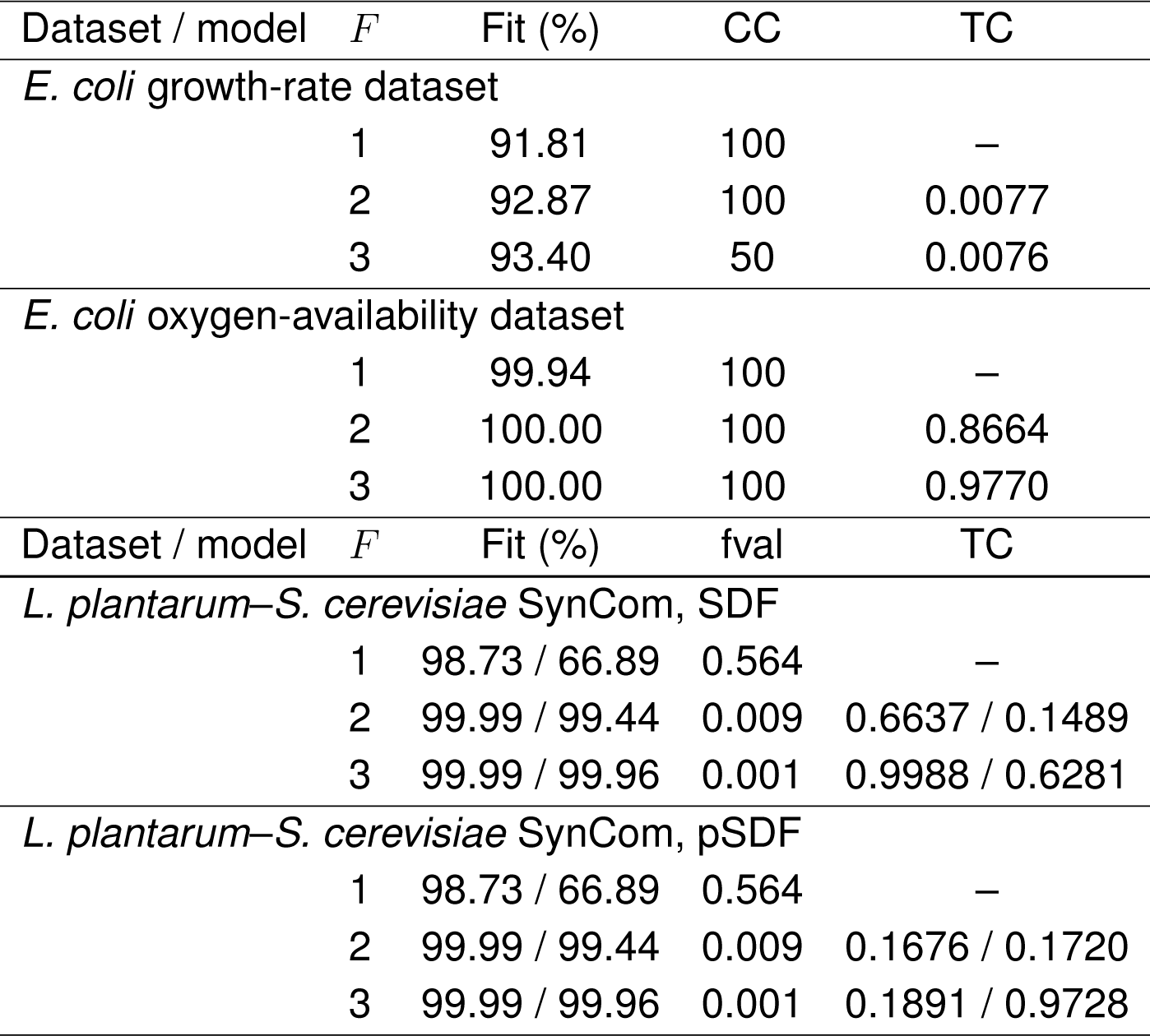
Model-selection diagnostics for PARAFAC, SDF, and partial SDF models.

| Dataset / model | *F* | Fit (%) | CC | TC |
|---|---|---|---|---|
| *E. coli* growth-rate dataset |  |  |  |  |
|  | 1 | 91.81 | 100 | – |
|  | 2 | 92.87 | 100 | 0.0077 |
|  | 3 | 93.40 | 50 | 0.0076 |
| *E. coli* oxygen-availability dataset |  |  |  |  |
|  | 1 | 99.94 | 100 | – |
|  | 2 | 100.00 | 100 | 0.8664 |
|  | 3 | 100.00 | 100 | 0.9770 |
| Dataset / model | *F* | Fit (%) | fval | TC |
| *L. plantarum*–*S. cerevisiae* SynCom, SDF |  |  |  |  |
|  | 1 | 98.73 / 66.89 | 0.564 | – |
|  | 2 | 99.99 / 99.44 | 0.009 | 0.6637 / 0.1489 |
|  | 3 | 99.99 / 99.96 | 0.001 | 0.9988 / 0.6281 |
| *L. plantarum*–*S. cerevisiae* SynCom, pSDF |  |  |  |  |
|  | 1 | 98.73 / 66.89 | 0.564 | – |
|  | 2 | 99.99 / 99.44 | 0.009 | 0.1676 / 0.1720 |
|  | 3 | 99.99 / 99.96 | 0.001 | 0.1891 / 0.9728 |

**Supplementary file 1.** Supplementary file 1 Ecoli_Growth_top100_reactions_by_component.csv

**Supplementary file 2.** Supplementary file 2 Ecoli_O2limit_top100_reactions_by_component.csv

**Supplementary file 3.** Supplementary file 3 LAB_Shared_condition_component_top100_reactions.csv

**Supplementary file 4.** Supplementary file 4 LAB_Species_specific_component_top100_reactions

**Supplementary file 5.** Supplementary file 5 Yeast_Shared_condition_component_top100_reactions.csv

**Supplementary file 6.** Supplementary file 6 Yeast_Species_specific_component_top100_reactions.csv

**Supplementary file 7.** Supplementary file 7 Reaction_list_and_pathway.xlsx

**Supplementary file 8.** Supplementary file 8 Medium components and constraints.xlsx

**Supplementary file 9.** Supplementary file 9 KEGG_enrichment_data.xlsx

